# Relationships between wave exposure and macroalgal traits alter carbon fluxes across macroalgal forests

**DOI:** 10.64898/2026.12.27.775748

**Authors:** Lydia J White, Ruby Fries, Camilla Gustafsson, Anna Vesanen, Alf Norkko

## Abstract

Filamentous algae have proliferated within wave-sheltered, semi-enclosed coastal waters in response to ocean warming and high nutrient inputs. The replacement and colonisation of macroalgal forests by filamentous algae alter coastal communities, but the consequences for individual carbon fluxes and net carbon budgets remain unclear. We explored how structural and physiological traits related to carbon cycling in *F. vesiculosus* varied across a wave-exposure gradient, using a combination of mesocosm experiment and in situ surveys. Wave exposure significantly altered macroalgal epiphytes, with increased density of filamentous algal epiphytes and sessile invertebrates in sheltered environments associated with increased release of dissolved organic carbon (DOC), both as mass-normalised rates and area-scaled fluxes. Although wave exposure restructured *F. vesiculosus* traits, this did not translate into differences in primary productivity and respiration, or bulk carbon stocks. Similar forest-scale carbon cycling can therefore be maintained through different combinations of thallus morphology, physiology, density and epiphytic biomass. Further expansion of filamentous algal turfs and epiphytes could increase fluxes of DOC into the water column. However, the apparently labile nature of this carbon pool, compared with DOC released by canopy-forming macroalgae, suggests that it will primarily fuel the local microbial loop rather than contribute to long-term carbon sequestration. Future studies should integrate simultaneous estimates of photosynthesis, respiration and DOC release, across the entire community associated with a foundation species, rather than scaling up measurements from small fragments, to develop more complete carbon budgets.

## Introduction

Brown macroalgae are foundation species of coastal ecosystems, often forming extensive underwater forests providing high-value ecosystem services (Eger et al., 2023). They make significant contributions to carbon drawdown via carbon fixation, hold substantial quantities of carbon within their tissues (Krause-Jensen & Duarte, 2016; Smale et al., 2020) and represent an important trophic subsidy in the form of detritus (Krumhansl & Scheibling, 2012). Macroalgae use photosynthesis to fix carbon into carbohydrates, with their cell walls containing fucose-containing sulfated polysaccharides (FCSPs; Deniaud-Bouët et al., 2017), highly resistant to degradation. They release 14–35% of their fixed carbon as Dissolved Organic Carbon (DOC), with up to 50% being FCSPs (Buck-Wiese et al., 2023). FCSP degradation relies on specialized bacteria needing numerous enzymes (Sichert et al., 2020; Vidal-Melgosa et al., 2021), enabling its long-term persistence in the environment, offering a potential carbon sequestration pathway independent of algal growth.

Macroalgal forests thrive in dynamic, wave-exposed environments, with wave exposure gradients strongly influencing the pools and flows of carbon within them (Bekkby et al., 2019; Gilson et al., 2023). Adult kelp density and standing biomass is positively correlated with wave exposure (Pedersen et al., 2012), with increased nutrient uptake and/or availability (Hepburn et al., 2007), supporting establishment of a greater number of individuals. Macroalgal forests in exposed regions contribute a larger quantity of detrital production, with individuals and fragments more easily dislodged due to wave energy (Gilson et al., 2023), resulting in more detrital biomass available for export and potentially burial.

Hydrodynamic forcing imposes drag on macroalgal forests, selecting for more streamlined morphologies and characteristics that promote resistance to breakage (Fowler-Walker et al., 2006; Hurd & Pilditch, 2011). In areas of high wave exposure, epiphytes on kelp fronds are scarce (Pedersen et al., 2012) and individuals can have short, streamlined (de Bettignies et al., 2013) but highly numerous, fronds, (Rustas et al., 2026; Ruuskanen & Bäck, 1999) minimising dislodgement risk. In contrast, sheltered environments have increased epiphyte loads (Pedersen et al., 2012) and longer, less streamlined, frond morphology (Bekkby et al., 2014).

Links between individual-level photosynthetic rates and traits that determine resource acquisition, e.g. thallus dry matter content (TDMC; analogous to leaf dry matter content) and surface area: volume, are well documented across macroalgal groups under controlled conditions (e.g. Bracken et al., 2026; Machado & De Oliveira, 2026). Dense short fronds, with tougher tissues (i.e. higher TDMC), in exposed habitats suggests a trade-off between mechanical resistance and light-harvesting investment (Rustas et al., 2026). The presence of dense epiphytes growing at the algae-seawater interface has the potential to reduce the net flux of oxygen, or DOC, from macroalgal tissues, yet simultaneously might enhance overall fluxes (i.e. from host & epiphytes) via epiphytes releasing DOC and oxygen themselves. For example, filamentous algae, the category which most epiphytic algae fall into, have some of the highest recorded DOC production rates among all macroalgae (Paine et al., 2021). As such, increasing wave exposure is expected to be associated with shorter, denser and more robust thalli, lower epiphyte loads, and shifts in tissue chemistry with knock-on consequences for mass-normalised oxygen and DOC fluxes. How such intra-specific trait variability could be buffered at the forest scale by variation in local thalli density is unclear, and requires testing (Griffin et al., 2026).

Within the Baltic Sea, the dominant forest-forming macroalgae is *Fucus vesiculosus*, which inhabits shallow rocky areas down to a maximum depth of ∼ 5 m (Bäck & Ruuskanen, 2000; Rinne & Salovius-Laurén, 2020). Due to eutrophication-related reductions in water clarity and light penetration, *F. vesiculosus* has adjusted its depth range closer to the surface, resulting in reduced habitat area, and therefore reduced total production (Kautsky et al., 1986). Coastal waters in the Baltic Sea commonly experience marine heat waves (Goebeler et al., 2022), which combined with elevated nutrient levels, promotes growth of opportunistic epiphytic algae (Kangas et al., 1982; Werner et al., 2016). In exposed outer coasts of the Baltic Sea, *F. vesiculosus* is cleaner with little epiphytic growth due to whiplash from water movement(Ruuskanen et al., 1999). Here, they also experience recurring summer upwelling events that cool surface waters and replenish nutrients (Lehmann & Myrberg, 2008). We used a combination of field sampling and mesocosm experiments, to explore how wave exposure might alter the carbon cycling capacity of *F. vesiculosus*. Specifically, we explored how (1) structural (e.g. frond length; Table 1) and physiological traits (e.g. photosynthetic rates) associated with carbon cycling are related to each other, and (2) how these traits show intraspecific trait variation due to wave exposure and nutrient availability. Combining individual-level trait responses with surveys of local *F. vesiculosus* forests we next tested whether, per square metre of forest, more wave exposed sites have (3) increased rates of dissolved organic carbon release, net primary productivity and respiration and (4) higher tissue-bound carbon stocks.

**Table 1.** Traits describing ecological mechanisms related to carbon cycling processes.

| **Trait** | **Carbon cycling processes** | **Functional Role &<br>Ecological Mechanisms** | **References** |
|---|---|---|---|
| **Physiological traits** |  |  |  |
| **Net photosynthetic rate (µmol C g<sup>−1</sup> dwt hr<sup>−1</sup>)** | Net Primary Production | Represents the net rate of inorganic carbon assimilation into algal biomass (host & epiphytes). | (Binzer et al., 2006; Tait & Schiel, 2010) |
| **Respiration rate<br>(µmol C g<sup>−1</sup> dwt hr<sup>−1</sup>)** | Carbon loss / Metabolic cost | Represents basal metabolic carbon consumption (host, epiphytic algae & sessile invertebrates); balances with photosynthesis to determine net carbon gain. | (Bulleri et al., 2026; White & Davoult, 2022) |
| **Dissolved organic carbon release (µmol C g<sup>−1</sup> dwt hr<sup>−1</sup>)** | Microbial loop & Refractory DOC | Exudation of fixed carbon into the water column, fuels microbial respiration and contributes to long-term refractory carbon pools. | (Feng et al., 2026; Wada et al., 2007) |
| **Structural traits** |  |  |  |
| **Number of fronds (ind<sup>−1</sup>)** | Standing stock & Detrital export | Determines total photosynthetic surface area and overall biomass accumulation per individual. Greater number of fronds reduces hydrodynamic stress, promoting structural stability. | (Littler & Littler, 1980; Rustas et al., 2026) |
| **Maximum frond length (cm)** | Carbon storage & Canopy shading | Drives vertical light capture and determines exposure to hydrodynamic forcing and susceptibility to wave-induced breakage (which exports particulate organic carbon, POC). | (Littler & Littler, 1980; Mauffrey et al., 2020; Stewart & Carpenter, 2003) |
| **epiphyte density<br>(g host g<sup>−1</sup>)** | Carbon attenuation & Grazing | Shades host tissues (reducing host photosynthesis) and increases tissue drag, accelerating erosion/dislodgement and thus POC export. | (Krumhansl et al., 2011; Sogn Andersen et al., 2019) |
| **C:N (mol:mol)** | Decomposition & Sequestration potential | Controls tissue palatability and microbial breakdown rates; higher C:N correlates negatively with decomposition, enhancing long-term carbon sequestration potential. | (Enríquez et al., 1993; Pedersen et al., 2021) |
| **Thallus dry matter content (mg g<sup>−1</sup>)** | Biomass recalcitrance, Persistence & Primary production | Reflects structural toughness and cell wall density; high TDMC promotes hydrodynamic tolerance and resistance to herbivory, prolonging carbon residence time. Simultaneously associated with slower resource acquisition due to reduced investment in photosynthetic pigments. | (Bracken et al., 2026; Elger & Willby, 2003; Mauffrey et al., 2020) |

## Material & Methods

### Study area & sampling

*F. vesiculosus* populations were sampled from six different sites, three moderately sheltered and three exposed, within the Tvärminne archipelago (Fig. 1). Wave exposure was estimated at the site level using data layers from the Finnish Environment Institute (SYKE) open-source library which used a nested-grid that includes finer grids with input fetch values to model wave exposure for the Finnish coast (https://www.syke.fi/en/environmental-data/downloadable-spatial-datasets).The model classifies habitats along a possible gradient of 1 to 7, with 7 being the most exposed; (Isæus & Rygg, 2005), our ‘sheltered sites’ varied from 3 (Brännskär and Joskär) to 4 (Halsholmen) and ‘exposed sites’ were all classified as 6 (Långskär, Spikarna and Storlandet; Fig. 1).

**Figure 1.**
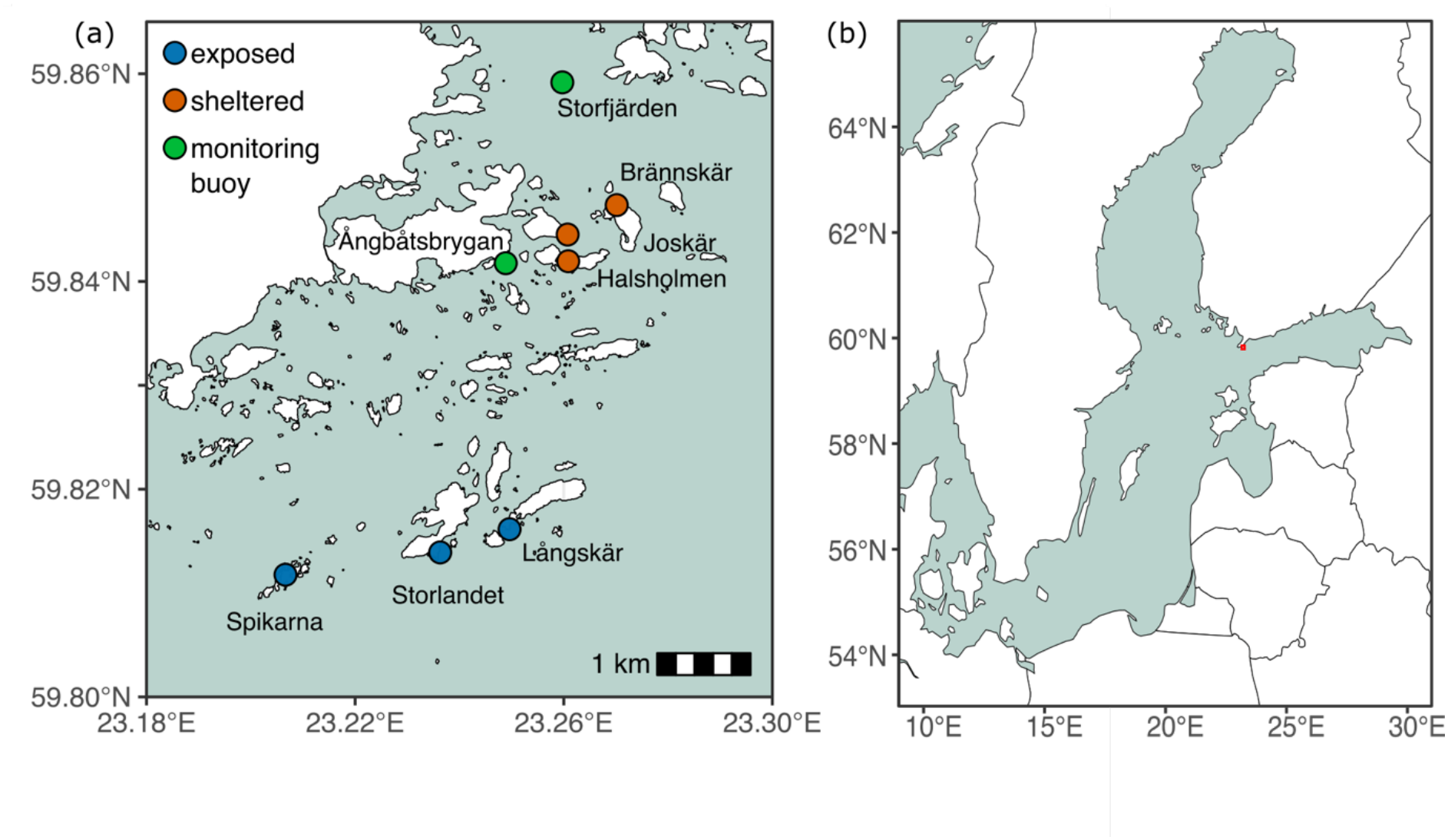
Map of (a) wave-exposed and moderately sheltered sites (n = 3, for both exposure categories) and local monitoring buoys within the Tvärminne archipelago in the northern Baltic Sea at the entrance to the Gulf of Finland used within the study, with (b) geographical context.

Five mature *F. vesiculosus* (hereafter *Fucus*) individuals were collected in mesh bags, from depths of ∼2 m at three exposed and three sheltered sites (i.e. 30 individuals in total). Specifically, each week, one exposed and one sheltered site were sampled, over a period of 3 weeks from 14.08.2023 to 08.09.2023. Individuals were immediately transported back to the lab in buckets of seawater and underwent a series of mesocosm incubations and morphological measurements. To characterise standing stock of biomass of *Fucus* communities, five quadrats (0.25 m2) were placed haphazardly along a 30 m transect, laid at ∼2m depth within the macroalgal forest at each site. Density of mature canopy-forming *Fucus* individuals (> 15cm in height) were recorded, before being destructively sampled and returned to lab. Total wet biomass of *Fucus* and its epiphytes was quantified for each quadrat. To characterise dissolved nutrient concentrations within the water column, water samples were collected from 1 m depth at all sites via 2L Limnos on the last sampling occasion.

A shallow (4m depth) Monicoast YSI buoy close to sheltered field sites (Fig. 1; Ångbåtsbrygan) suggested temperature was reasonably stable during the experimental period (Fig. S1; 18.32°C ± 0.02; hourly mean ± SEM). In contrast, a deep (32m) Monicoast YSI buoy (Fig. 1; Storfjärden); in the transition zone between the open Baltic Sea and the mouth of the Pohjanpitäjänlahti fjord-like estuary, open to typically south-westerly winds, suggests that three upwelling events, occurred during the study (Fig. S1; 16.05°C +/− 0.08; https://www.helsinki.fi/en/research-stations/tvarminne-zoological-station/research/monicoast), likely influencing our exposed field sites.

### Physiological traits

Physiological traits such as photosynthetic and respiration rates, and DOC release were estimated via mesocosm incubations of sampled *Fucus* individuals. Individual sporophytes were shaken gently in water to release mobile epifauna, keeping sessile epiphytic algae and invertebrates intact, and placed into individual mesocosms (33 L) and left to acclimate for approximately 3 hours. Mesocosms were situated within a climate-controlled room set to 17 °C, chosen to match average August temperatures within the archipelago (Goebeler et al., 2022). Mesocosms were lit by LED lamps (AQUAMEDIC Aquarius 120) and oxygen supplied via air stone bubblers. Five mesocosms holding just seawater acted as controls to account for any biological activity in the background water, and were run in parallel with *Fucus* mesocosms, i.e. repeated each week.

Photosynthesis and respiration of entire *F. vesiculosus* sporophytes (i.e. with epiphytes) were measured via photorespirometry. Air bubblers were replaced with aquarium pumps (Eheim, 300L per hr) to ensure water circulation within a closed water system. Oxygen evolution, as a proxy for carbon fixation and metabolism, was measured over consecutive light and dark incubations. Light incubations reflected conditions when the organisms were undergoing photosynthesis and respiration simultaneously, (PAR = 163 μmol photons m−2 s−1, RBRsolo logger with LI-192 Underwater Quantum Sensor), and were followed by dark incubations, reflecting night conditions when the organisms were no longer photosynthesizing, just respiring (PAR < 1). For each incubation, O_2_ concentrations were measured at the beginning of the incubation and then again after 30 minutes (White et al., 2018), using a ProSolo Optical Dissolved Oxygen Meter (YSI).

Next, aquarium pumps were replaced with air bubblers, and 24-hour incubations for measurement of dissolved organic carbon (DOC) were initiated (Hellige et al., 2026). Lamps were set to a light/dark ratio of (18:6), including 1 hour of dusk and dawn, to reflect ambient day length at the onset of the study. Water samples of 100ml were removed from each mesocosm at the beginning and end of a 24-hour period using acid washed PET bottles (Hall et al., 2022), filtered, fixed and analysed (see water chemistry section below).

### Structural traits

Following incubations, a small section of distal frond (approx. last 5cm) from each incubated *Fucus* individual, was freeze-dried at −55 °C for 24 hours. Freeze-dried material was then homogenized into 2 mL sterile plastic vials using a ball mill (Retsch MM 400). When present, epiphytic filamentous algae were also freeze-dried and homogenized following the same method. Carbon and nitrogen concentrations of the *Fucus* and filamentous algal samples were measured via a Sercon Isotope Ratio Mass Spectrometer and subsequently, a C:N,-ratio was calculated. This indicates the quantity of recalcitrant structural compounds relative to Nitrogen-rich photosynthetically active tissues (Mauffrey et al., 2019; Weykam et al., 1996).

Maximum length of *F. vesiculosus* individuals was measured as the distance from the longest frond to the base of the holdfast (Mauffrey et al., 2020). Epiphytes were removed from thalli, collected, and weighed, separately for filamentous algae and sessile invertebrates. *Fucus* biomass was weighed, and the number of separate fronds enumerated (Ruuskanen & Bäck, 1999). *Fucus* and epiphytes (sessile invertebrates and filamentous algae) associated with each individual were oven-dried at 60°C for 72 hours until a constant mass was reached to quantify wet-dry biomass relationships, separately for *F. vesiculosus,* epiphytic algae and sessile invertebrates. Thallus Dry Matter Content (TDMC), was calculated as the ratio between dry and wet *Fucus* mass, representing the proportion of structural compounds and water-filled—and therefore mainly photosynthetically active—tissues (Bracken et al., 2026; Mauffrey et al., 2020).

### Water chemistry

Water samples taken from field sites for Dissolved Inorganic Nitrogen and Phosphorus (DIN, DIP) were filtered and analysed using a continuous flow auto-analyser following the protocols in Hansen & Koroleff (1999) for DIN (Koistinen et al., 2020a) and DIP (Koistinen et al., 2020b). Water samples taken from mesocosm incubations were filtered using pre-combusted GF/F filters, fixed with 6% HCl in pre-combusted glass vials with acid-washed lids and stored in the fridge. Concentrations of DOC were determined using a Shimadzu TOC-V_CPH_-analyzer.

### Data treatment & analysis

To calculate oxygen fluxes, starting O_2_ concentrations (mg l^-1^) were subtracted from end concentrations, multiplied by the total volume of water in the mesocosm (33 L) and divided by the duration of the incubation to give fluxes in mg O_2_ per mesocosm per hour. To account for potential oxygen production and consumption in the surrounding sea water, the mean O_2_ flux of five control mesocosms containing sea water was subtracted from the flux of each *F. vesiculosus* mesocosm. Concentrations were then standardized per gram of dry *F. vesiculosus*, to allow comparisons between different sized individuals, and converted to carbon assuming a quotient of 1 and 1.2 for photosynthesis and respiration, respectively (Anton et al., 2009) giving a final flux in ug C hr^-1^ gDW^-1^ *of F. vesiculosus*. The same approach was used for DOC fluxes, with average flux of DOC from control mesocosms subtracted from *Fucus* treatments to account for DOC fluxes attributed to organism within the water.

To assess how wave exposure and dissolved nutrient variables (n = 4, site-level predictors) correlated with physiological and morphological traits (n = 11) of *F. vesiculosus*, we built a correlogram showing the significant Spearman correlations (‘cor_pmat’ function) between all the raw variables (n = 28, *Fucus* individuals). One sample of filamentous epiphytic algae from Halsholmen (sheltered) and one water sample from Spikarna incubations were contaminated during elemental analysis, leading to a reduced sample size (i.e. 28 instead of 30) for correlations, multivariate analysis and statistical models on these specific variables. To determine which environmental variables most strongly influenced traits, we performed a redundancy analysis (RDA, ‘rda’ function) between the four environmental variables. We computed the variance inflation factor (VIF, ‘vif.cca’ function) to check for multicollinearity (James et al., 2022). We verified the significance of the full RDA model using the ‘anova.cca’ function (1000 steps) and we performed a forward model selection procedure (‘ordiR2step’ function) based on the adjusted R^2^ of the full model and a p-value of 0.05 (9999 permutations; Blanchet et al., 2008).

*Fucus* individuals separated along RDA1 with distinct clustering of individuals from exposed and sheltered sites. We therefore fitted linear mixed models (LMM; lme4 and lmerTest) to individual-level traits and survey data, with exposure as a fixed variable (n = 2, exposed and sheltered) and site as a random intercept (Response ∼ exposure + (1 | site) to determine if there were significant differences between exposure categories. Denominator degrees of freedom and *p*-values were estimated using Kenward–Roger approximations and exposure-specific slopes and pairwise contrasts were extracted using emmeans. Model assumptions of residual normality and homoscedasticity were verified via inspecting QQ plots of model residuals (Zuur et al., 2009, 2010) and using Shapiro–Wilk tests (stats), Levene’s tests (car), and simulation-based or normalized residual diagnostics (DHARMa & nlme). *Fucus* biomass was log transformed prior to model fitting to meet residual normality assumptions. For *Fucus* nitrogen content and filamentous algae C:N, which exhibited heterogeneous residual variance between exposure categories, we fitted variance-weighted LMMs (nlme) incorporating exposure-specific residual variance structures (varIdent(form = ∼ 1 | exposure)). Water column nutrient concentrations (*n* = 3, sites per exposure) were compared between exposures via one-way linear models.

Because area-scaled standing stocks and fluxes represent products of quadrat-level biomass and individual mass-normalized rates or carbon fractions, we propagated uncertainty across both sampling levels and implemented a two-stage non-parametric hierarchical bootstrap (dplyr; 5,000 iterations; Davison & Hinkley, 1997; Saravanan et al., 2020). Within each bootstrap iteration, we first resampled sites (n = 3) with replacement within each exposure category and followed by within-site resampling with replacement of quadrats (*n* = 5) and individual fronds (*n* = 4–5). For each bootstrap replicate, site-level areal stocks and fluxes were computed as the product of mean quadrat *Fucus* biomass (g DW m⁻²) and mean mass-normalized epibiont biomass, invertebrate biomass, carbon fraction, or carbon flux rate, and averaged across sites within each exposure regime. From the resulting 5,000 bootstrap distributions, we calculated exposure-level means, 95% percentile confidence intervals, and two-tailed *p*-values for the difference between exposed and sheltered shores. All data analysis was performed using R (version 4.5.3).

## Results

### Traits associated with carbon cycling

The final RDA model, determined using a forward model selection procedure, explained 39.41% of the intra-specific trait variability (model adj. R^2^) and included three variables, DIN (*p* < 0.001), DIP (*p* = 0.004), and wave exposure model (*p* = 0.032). Regarding the individual effect of environmental variables, wave exposure model (27.51%), DIN (29.55%), and DIP (15.13%) were the most influential variables according to their marginal effect.

The first two axes accounted for 72.5 and 18.4% of the RDA model variance, respectively. Individuals from ‘exposed’ sites and ‘sheltered’ sites were clearly separated along the first axis of the RDA (Fig. 2a). On the ordination of the site-level environmental variables (Fig. 2b), wave exposure model and DIN grouped on the positive side of the first axis while DIP grouped on the negative side of the second axis. Consequently, wave exposed sites were linked to higher DIN concentrations, and were characterized by *Fucus* individuals with relatively higher number of fronds and higher thallus dry matter content (Fig. 2c & Fig. 3). Conversely, sheltered sites were associated with lower DIN concentrations (Fig. 2b & Fig. S2) and were characterized by *Fucus* individuals with relatively higher maximum frond lengths, higher algal and invertebrate epiphyte density, higher C:N of *Fucus* tissue and higher DOC fluxes (Fig. 2c). C:N of *Fucus* negatively associated with exposure was driven predominantly by significantly lower tissue N content at sheltered sites (Fig. S3 & Table S1). The second axis corresponded to a DIP gradient, separating the sheltered sites each into two sub-groups, with Halsholmen presenting higher DIP concentrations (Fig. S2), characterized by *Fucus* individuals with higher C:N of their filamentous algal epiphytes (Fig. 2c), which was driven by relatively lower N content and higher C content at Halsholmen (Fig. S3 & Table S1).

**Figure 2.**
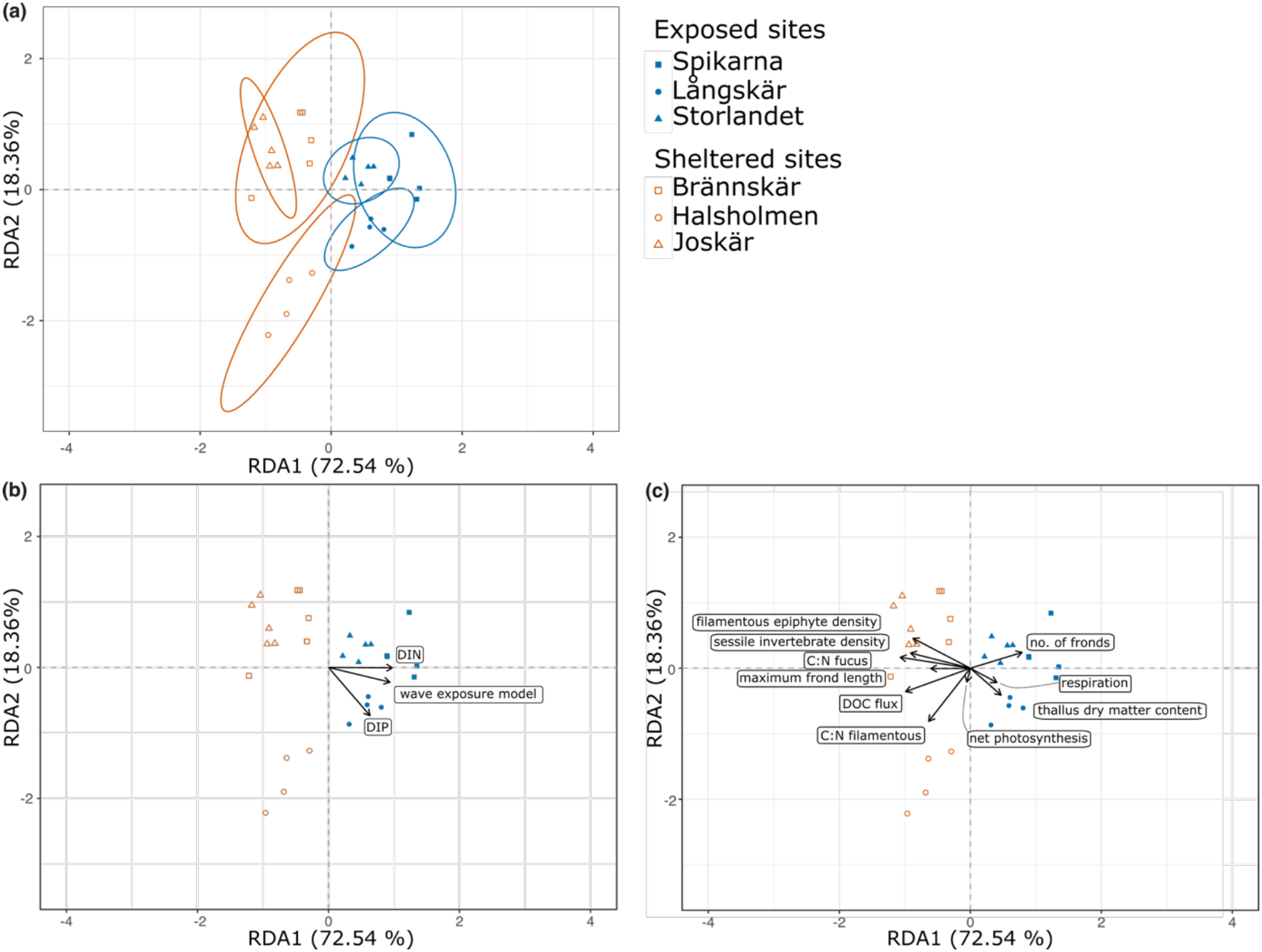
Redundancy analysis plots (RDA, axis 1 and 2) focusing on (a) morphological and physiological traits of *Fucus* vesiculosus individuals sampled across 6 sites in Tvärminne archipelago as explained by the set of site-level environmental variables related to wave exposure and nutrient availability composing the most parsimonious model, (b) the selected site-level environmental variables wave exposure category, DIN and DIP, and (c) the structural and physiological traits deemed important for carbon cycling. In (a), inter-individual distances are Euclidean while in (b) and (c) angles between all vectors reflect linear correlations. Across all plots, individuals (points, n = 28) from different sites are represented by different symbols with colour indicating exposure category (blue = exposed, orange = sheltered).

**Figure 3.**
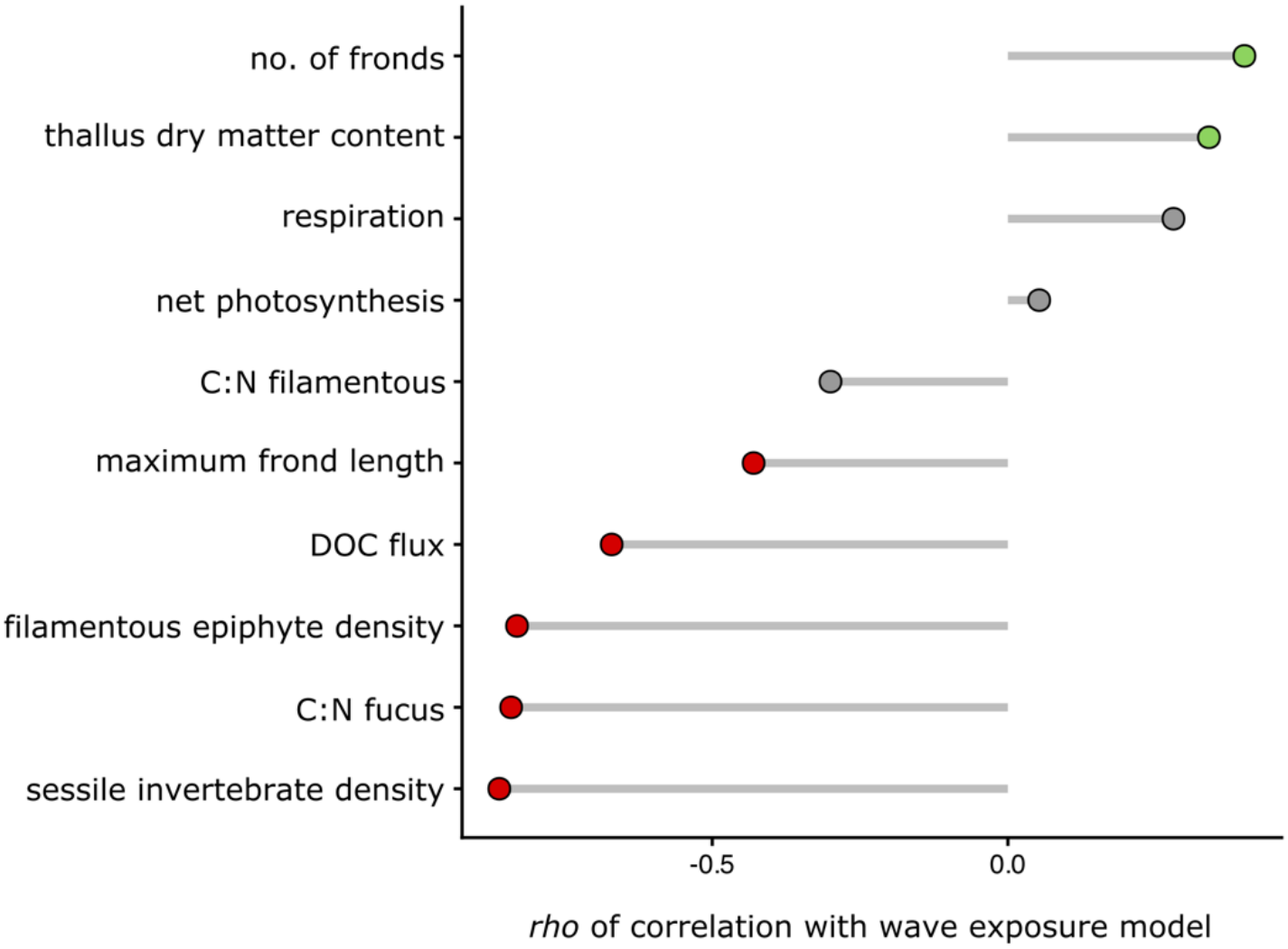
Spearman’s rank correlation coefficients (ρ) between wave exposure model and each trait (n = 28), where traits with a significant coefficient (p < 0.05) are highlighted green for positive associations and red for negative associations.

### Traits scaled up per unit area of macroalgal forest

Total biomass and density of *Fucus* per square metre was comparable between exposed and sheltered sites (LMM: *F_1,4_* = 3.351, *p* = 0.141 & *F_1,4_* = 0.002, *p* = 0.963, respectively; Fig. 4).

**Figure 4.**
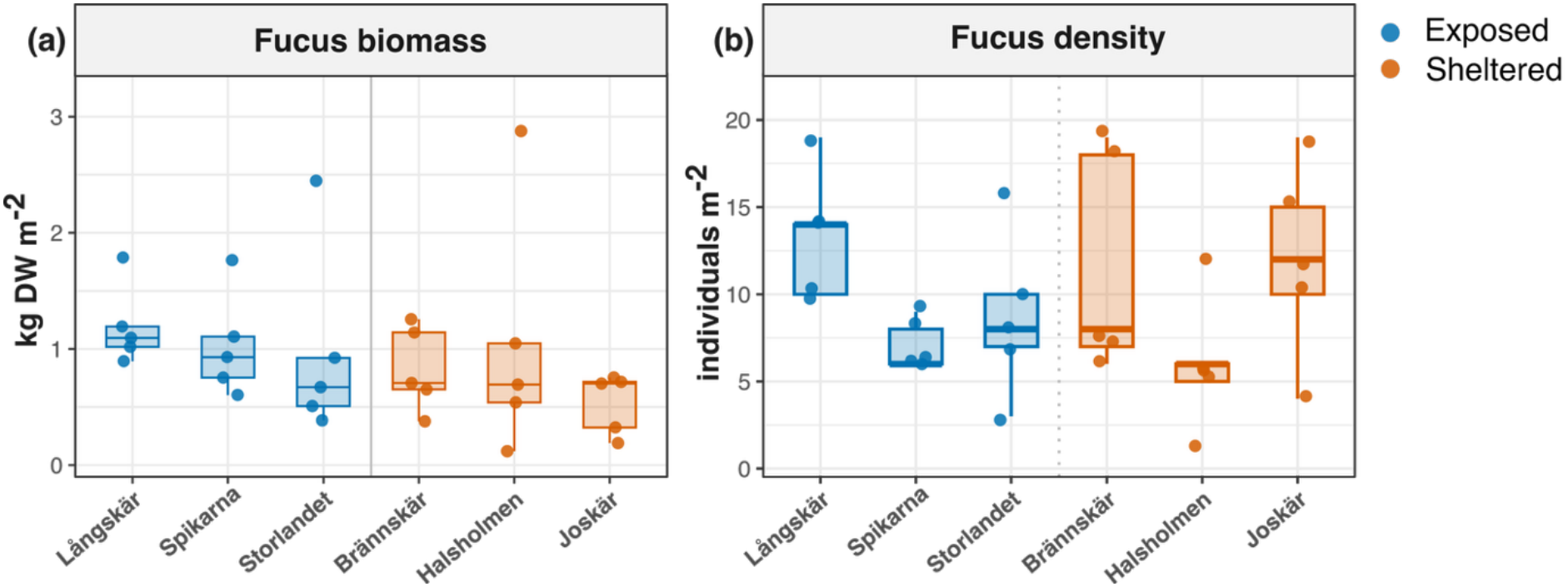
Box and whisker plots of (a) total *Fucus* vesiculosus biomass per m^-2^ and (b) density of *F. vesiculosus* individuals per m-2 sampled across 3 wave exposed and 3 moderately sheltered sites in Tvärminne archipelago (n = 5, for all sites). The centre line indicates the median, the bottom and top hinges of the box and whiskers plot correspond to the 25th and 75th percentiles, and the bottom and top whiskers extend from the hinge to the lowest and highest value, respectively (maximum 1.5× interquartile range from the hinge). Outliers are plotted individually.

Density of filamentous epiphytic algae and of sessile invertebrates associated with *Fucus* was higher at sheltered sites (32g DW filamentous epiphytes m^-2^ & 62 g DW sessile invertebrates m^-2^; Fig. 5) and negligible at wave exposed sites (7g DW filamentous epiphytes m^-2^ & 4 g DW sessile invertebrates m^-2^; p = 0.0012 & p < 0.001, respectively; Table S2).

**Figure 5.**
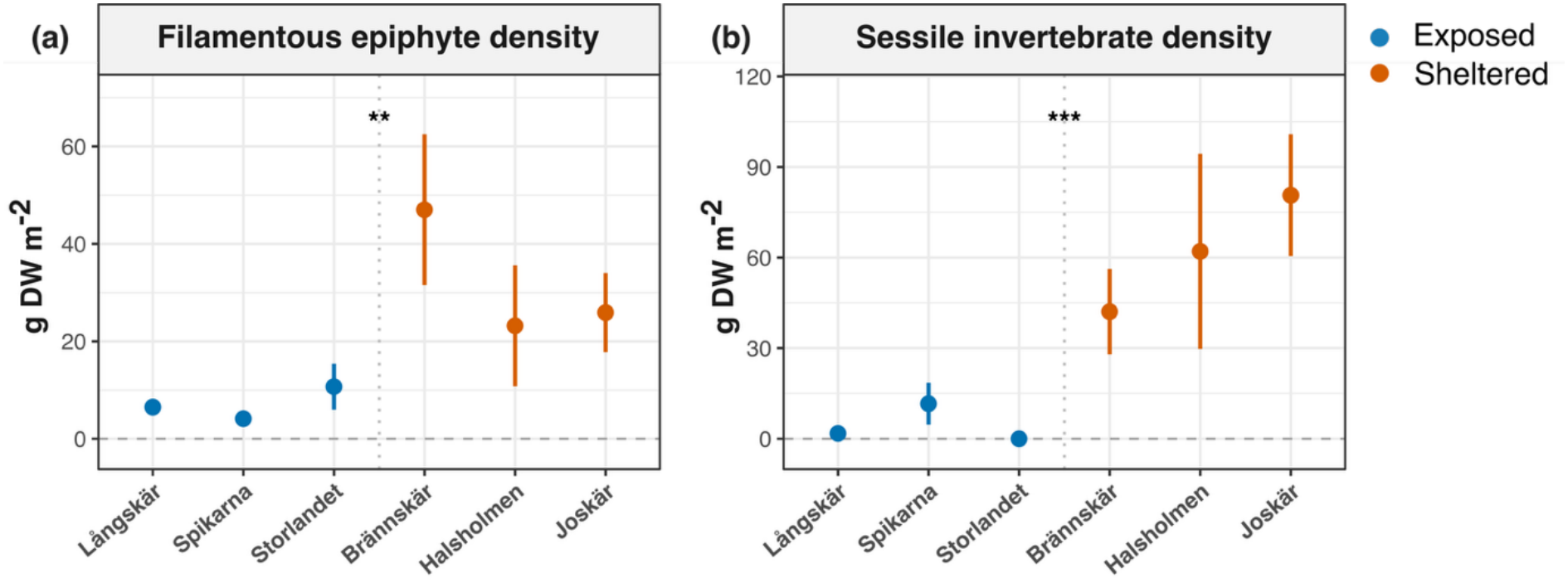
Area-scaled density of (a) filamentous epiphytic algae and (b) sessile invertebrate epibiota associated with *F. vesiculosus* sampled across exposed and sheltered sites (*n* = 3 sites per exposure regime) in Tvärminne archipelago. Points represent bootstrap means with 95% percentile confidence intervals derived from a two-stage non-parametric hierarchical bootstrap (5,000 iterations) propagating uncertainty across quadrat-level *Fucus* biomass (*n* = 5 quadrats site⁻¹) and mass-normalized density measurements (*n* = 5 individuals site⁻¹). Differences between exposure regimes from two-tailed empirical *p*-values from the bootstrap difference distributions, are indicated with asterix (p value < 0.001 ***, p value < 0.01 **).

Carbon stocks bound within *Fucus* were comparable between sheltered and wave exposed sites (p = 0.519), whereas carbon stocks of associated filamentous algae were considerably higher at sheltered sites than exposed (p = 0.002; Fig. 6ab, Table S2). Fluxes of net photosynthesis and respiration were comparable between sheltered and wave exposed sites (p = 0.525 & p = 0.682, respectively; Fig. 6cd, Table S2), driven by high variability within, and between, sites within exposure categories. DOC release scaled per unit of forest was higher at sheltered sites (p = 0.027, Fig. 6e, Table S2) compared to exposed.

**Figure 6.**
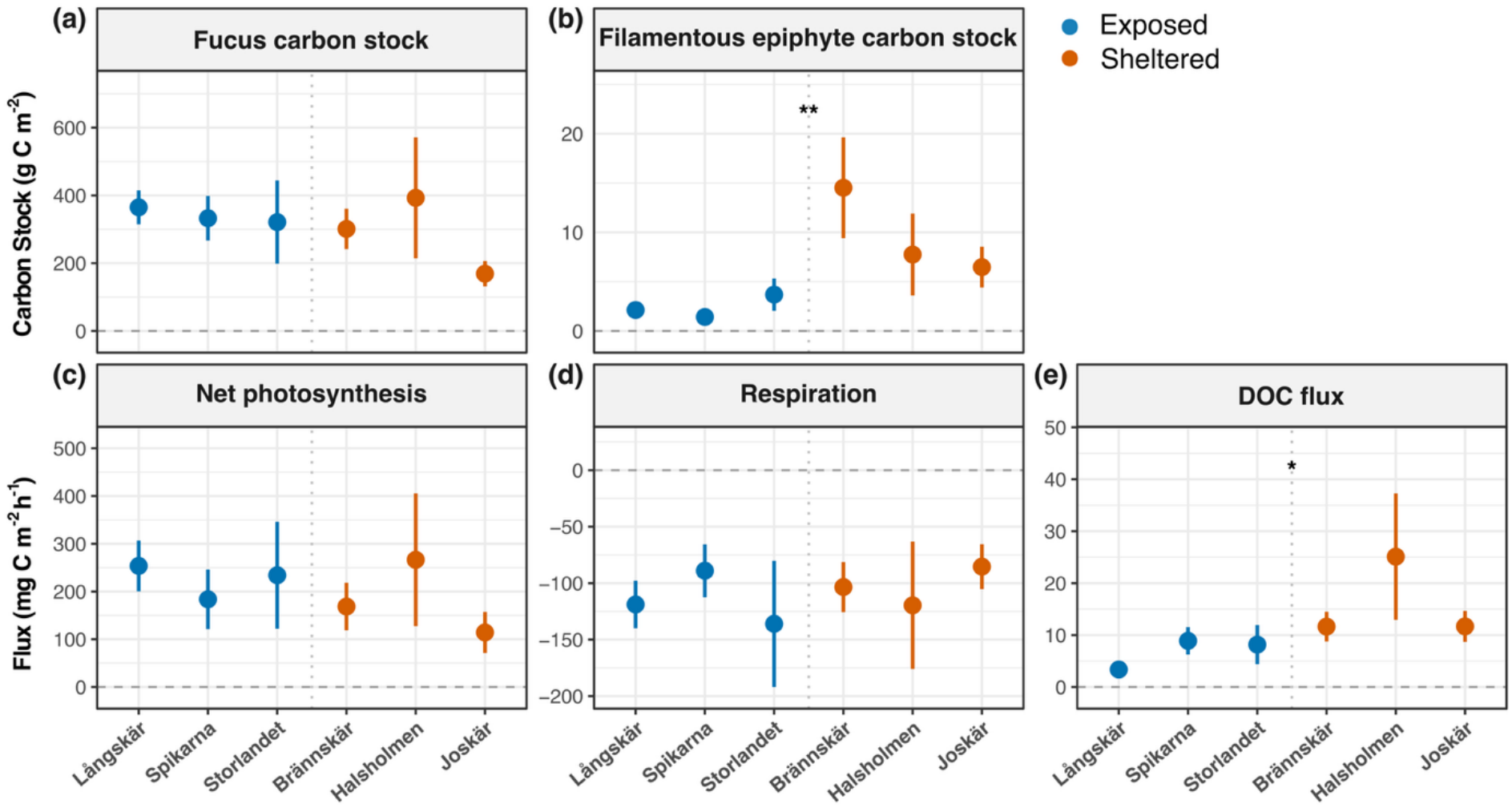
Area-scaled estimates of (a) carbon stocks of *F vesiculosus* and (b) its associated filamentous epiphytic algae, (c) Net photosynthesis, (d) Respiration and (e) flux of DOC of *F vesiculosus* (including associated community of epiphytic algae and sessile invertebrates) measured during mesocosm incubations, sampled across exposed and sheltered sites (*n* = 3 sites per exposure regime) in Tvärminne archipelago. Points represent bootstrap means with 95% percentile confidence intervals derived from a two-stage non-parametric hierarchical bootstrap (5,000 iterations) propagating uncertainty across quadrat-level *Fucus* biomass (*n* = 5 quadrats site⁻¹) and tissue carbon concentrations and mass-normalized flux measurements and (*n* = 5 individuals site⁻¹, except Spikarna [panel b] and Halsholmen [panel e], for which, n = 4). Differences between exposure regimes from two-tailed empirical *p*-values from the bootstrap difference distributions, are indicated with asterix (p value < 0.01 **, p value < 0.05 *).

## Discussion

Frond density and thallus dry matter content (TDMC) were positively associated with increased wave exposure, whilst maximum frond length was negatively correlated, suggesting a trade-off between mechanical resistance vs light harvesting capacity (Stewart & Carpenter, 2003; Rustas et al., 2026). High density of short fronds increases likelihood of self-shading, and thus reduced photosynthetic output, but provides increased tolerance to drag from wave forces (Starko & Martone, 2016). Similarly, higher TDMC indicates sporophytes have invested in dense, non-photosynthetic structural materials, and are therefore better equipped to withstand hydrodynamic forcing from waves (Starko & Martone, 2016), but at the expense of reduced photosynthetic pigments and thus capacity. Neither net photosynthesis nor community respiration, however, were strongly associated with the wave exposure gradient. Rates were expressed per gram of *Fucus*, therefore if *Fucus* photosynthesis and respiration were equal along the exposure gradient, the presence of epibiotic invertebrates on individuals at sheltered sites would be expected to increase *Fucus* -normalised respiration rates (White et al., 2021), consequently reducing net photosynthesis. This lack of correlation suggests presence of invertebrates and epiphytic algae might counteract potential differences in photosynthetic output of *Fucus* tissues themselves, although their presence complicates detecting direct effects.

Higher TDMC in exposed individuals suggests elevated concentrations of structural elements and storage carbohydrates, which includes FCSPs like fucoidan, which are highly resistant to degradation. In *F vesiculosus* a large fraction of DOC flux is made up of fucoidan (Buck-Wiese et al., 2023; Hellige et al., 2026), leading to our expectation of higher DOC release from exposed individuals with higher TDMC, however we observed the opposite. Both mass-normalised and area-scaled DOC fluxes were negatively associated with the exposure model. It is possible that lower fluxes of DOC from sheltered *Fucus* tissues were masked by the flux from epiphytic filamentous algae which have relatively higher rates of DOC release (albeit less resistant to degradation; Kennedy & Blain, 2025; Paine et al., 2021). Quantifying labile and recalcitrant fractions of DOC, via incubations of bulk DOC degradation (Hall et al., 2022) or directly via chromatography methods targeting specific carbohydrates (Hellige et al., 2026), might provide insight to the relative source of the bulk flux, under the assumption that *Fucus* would release a higher proportion of non-labile DOC in the form of FCSPs (Buck-Wiese et al., 2023), compared to its epiphytes. Whilst challenging to determine the relative contributions of epiphytes to community level fluxes, the results highlight the importance of considering the entire community of a foundation species and avoid scaling up measurements from small fragments.

We expected C:N ratio to correlate positively with TDMC, reflecting a biochemical shift away from nitrogen-rich proteins toward carbon-dense carbohydrates (Mauffrey et al., 2020; Sheppard et al., 2023), but we observed the opposite pattern, whereby TDMC and C:N ratios separated in opposite direction of the RDA, with C:N ratios of *Fucus* almost twice as high at sheltered sites compared to exposed. Differences in C:N ratio were driven predominantly by significantly lower N content in individuals from sheltered sites, compared to exposed, whilst carbon content was comparable. Similarly, nitrogen content was lower in sheltered filamentous epiphytic algae compared to that measured from the small quantity of epiphytes found at exposed sites. These consistent differences in N tissue content likely integrate differences in the timing and delivery of nutrients across the exposure gradient (Takolander, 2023), whereby exposed sites experience more effective nutrient renewal during wind-driven mixing or upwelling events (Lips et al., 2009). Local monitoring buoys suggested that three upwelling events might have occurred during our sampling period, with the strongest temperature gradient observed just before water column nutrients were sampled, potentially driving the observed differences in DIN. Nutrient concentrations, however, were only sampled once during the 3-week field campaign, at the site level, which limits our interpretation. Water flow is intrinsically linked to the delivery of nutrients to benthic organisms, as such it can be very challenging to disentangle the effects of nutrients from those of water movement in situ.

Presence of considerably higher epiphytic biomass occurring on *Fucus vesiculosus* from sheltered sites, relative to exposed, aligns with several other studies on *Laminaria hyperborea* (Pedersen et al., 2012; Sogn Andersen et al., 2019), where reduced water movement facilitates the accumulation and growth of epiphytes. Although epiphytic algae represented a significantly higher carbon stock at sheltered sites, compared to exposed, this was always less than ∼5% of the carbon stock bound within the *Fucus* itself. Carbon bound in filamentous epiphytes, however, is much more labile than that of kelp and *Fucoids* (Kennedy & Blain, 2025; White & Norkko, 2025), being rapidly turned over and metabolised back into DIC, consuming oxygen and potentially contributing to local deoxygenation in sheltered bays in the Baltic Sea (Norkko & Bonsdorff, 1996). Epiphytic algae represent an additional food source for grazers, with lower N content and C:N ratio than *Fucus*, providing a higher nutritional quality alternative (Goecker & Kåll, 2003; Takolander, 2023), that can harbour diverse consumer communities (Kraufvelin & Salovius, 2004). The consistently lower N content of epiphytic algae and *Fucus* tissues from sheltered sites compared to exposed suggests that palatability increases with wave exposure, regardless of the food source, with consequences for efficiency of carbon transfer from primary producers to grazers, whereby carbon could be more efficiently transferred to higher trophic levels in exposed areas.

Photosynthesis and respiration estimates were reasonably low, although comparable to other laboratory measurements of large canopy forming macroalgae (White et al., 2021). Our area-scaled respiration and net photosynthesis rates, were three times lower and about half, respectively, of rates observed for intertidal *F. vesiculosus* communities, measured via in situ photorespirometry chambers at saturating irradiance during August in Brittany (Bordeyne et al., 2015). Mesocosm measurements do not give a true reflection of processes happening in the field, partly due to the challenge of recreating realistic light conditions (White et al., 2021), but we can assume that the laboratory setting would have equal effect on individuals from exposed and sheltered habitats. Conversely, because water flow was standardized across treatments our flux measurements reflect persistent physiological and morphological acclimation to native wave exposure rather than instantaneous differences in diffusive boundary layer (DBL) thickness (Hurd, 2000; Hurd et al., 2014). *F. vesiculosus* at our sheltered sites (EUNIS Categories 3–4; Isæus & Rygg, 2005) commonly experience flow speeds below the ∼4–8 cm s⁻¹ mass-transfer saturation threshold, where thick DBLs restrict gas exchange (Hurd, 2000; Lichtenberg et al., 2017), whereas exposed sites (Category 6) remain well above saturation. Water flow in mesocosms therefore likely alleviated chronic external dissolved inorganic carbon limitation for sheltered individuals, meaning our measurements represent potential physiological rates under non-limiting mass transfer rather than realized *in situ* rates during calm conditions (Hurd, 2000; Lichtenberg et al., 2017).

Our measurements of DOC release were slightly lower, but still within one order of magnitude, than DOC fluxes measured from *F. vesiculosus* using the same mesocosm set up during autumn experiments (Hellige et al., 2026). Similarly, using standardized water flow may have removed trapping of exuded DOC within a thick boundary layer and its rapid consumption by surface-associated bacteria (Hall et al., 2022; Lichtenberg et al., 2017), it also excludes physical wave abrasion that would accelerate DOC leaching in exposed habitats. *In situ* incubations that could integrate simultaneous estimates of photosynthesis/respiration and DOC release, whilst reflecting local water flow rates, would provide more realistic estimates of these processes but are complicated by the contrasting times scales over which these processes occur (Buck-Wiese et al., 2023) and current limitations in instrument sensitivity.

Wave exposure primarily restructures structural traits of *F. vesiculosus,* with little consequence for rates of primary productivity and respiration, nor bulk carbon stocks. Similar forest-scale metabolism can therefore be maintained through different combinations of thallus morphology, physiology, density and epiphytic biomass. In contrast mass-normalised and area-scaled DOC fluxes were higher in sheltered environments, compared to exposed, likely driven by high density of filamentous epiphytes. This highlights that exposure can alter how carbon is processed within *Fucus* beds even when it does not produce a detectable difference in the overall carbon budget.

## Acknowledgements

This study was supported by the Jane and Aatos Erkko Foundation (A.N., A.V.), the Ella and Georg Ehrnrooth Foundation (A.N, L.J.W.), the Research Council of Finland (grant no.354454 to C.G.) and the Onni Talas foundation (R.F.). This is a publication from the Center for Coastal Ecosystem and Climate Change Research (www.coastclim.org). Authors declare no conflicts of interest.

## Data availability

The code that supports the findings of this study are available at https://github.com/lydiajanewhite/macroalgal-functional-traits-carbon-fluxes and data will be publicly available on the CoastClim repository https://bolin.su.se/data/coastclim-1 (doi: 10.17043/coastclim-1)

## Author contribution statement

**Lydia White:** conceptualization (lead), supervision (lead), methodology (lead), data curation (lead), formal analysis (lead), writing – original draft (lead), investigation (supporting), writing – review and editing (equal), funding acquisition (equal) **Ruby Fries**: Investigation (lead), data curation (supporting), formal analysis (supporting), writing – original draft (supporting), writing – review and editing (supporting), funding acquisition (equal) **Camilla Gustafsson**: conceptualization (supporting), supervision (supporting), writing – review and editing (equal), funding acquisition (equal) **Anna Vesanen:** Investigation (supporting), methodology, (supporting), writing – review and editing (supporting) **Alf Norkko:** conceptualization (supporting), funding acquisition (equal), resources (lead), writing – review and editing (equal)

## Supplementary Information

Tissue carbon content, nitrogen content, and C:N ratio of *F. vesiculosus* and associated filamentous epiphytes across exposed and sheltered shores (n = 3 sites per exposure regime). Values represent estimated marginal means with 95% confidence intervals (in brackets) derived from linear mixed-effects models (LMM) with wave exposure as a fixed effect and site as a random intercept. Models accounting for heteroscedasticity across exposure regimes via exposure-specific variance weights (varIdent) are indicated. Contrasts represent the fixed-effect difference (Exposed − Sheltered) with associated t-statistics, degrees of freedom (df), and p-values (significant p-values highlighted in bold, DW = dry weight).

| **Species** | **Variable** | **Model** | **Exposed Mean [95% CI]** | **Sheltered Mean [95% CI]** | **Difference (Exp - Shl) [95% CI]** | **t (df)** | **p-value** |
|---|---|---|---|---|---|---|---|
| *Fucus vesiculosus* | Carbon content (% DW) | LMM | 31.74 [27.97, 35.51] | 35.02 [31.26, 38.79] | -3.28 [-8.61, 2.05] | -1.71 (4) | 0.1624 |
| Filamentous epiphytes | Carbon content (% DW) | LMM | 33.61 [29.14, 38.07] | 29.52 [25.04, 34.01] | 4.08 [-2.24, 10.41] | 1.79 (4) | 0.1477 |
| *Fucus vesiculosus* | Nitrogen content (% DW) | LMM (varIdent) | 1.12 [0.90, 1.35] | 0.56 [0.39, 0.72] | 0.57 [0.28, 0.86] | 5.40 (4) | **0.0057** |
| Filamentous epiphytes | Nitrogen content (% DW) | LMM | 1.87 [1.56, 2.19] | 1.29 [0.98, 1.60] | 0.58 [0.14, 1.03] | 3.65 (4) | **0.0218** |
| *Fucus vesiculosus* | C:N | LMM | 35.26 [21.14, 49.37] | 77.03 [62.92, 91.14] | -41.77 [-61.73, -21.81] | -5.81 (4) | **0.0044** |
| Filamentous epiphytes | C:N | LMM (varIdent) | 21.15 [14.42, 27.88] | 28.08 [19.84, 36.31] | -6.93 [-17.91, 4.06] | -1.75 (4) | 0.1549 |

Area-scaled standing stocks and carbon fluxes of *Fucus* communities across exposed and sheltered shores (*n* = 3 sites per exposure regime). Values represent bootstrap means with 95% percentile confidence intervals (in brackets) derived from a two-stage non-parametric hierarchical bootstrap (5,000 iterations) propagating uncertainty across quadrat-level *Fucus* biomass (*n* = 5 quadrats site⁻¹) and mass-normalized trait measurements (*n* = 4–5 individuals site⁻¹). Differences between exposure regimes (Exposed vs. Sheltered) were evaluated using two-tailed empirical *p*-values from the bootstrap difference distributions (significant p-values highlighted in bold, DW = dry weight; DOC = dissolved organic carbon).

| **Variable** | **Units** | **Exposed Mean [95% CI]** | **Sheltered Mean [95% CI]** | **Difference (Exp - Shl) [95% CI]** | **p-value** |
|---|---|---|---|---|---|
| **Filamentous epiphyte biomass** | g DW m<sup>-2</sup> | 7.08 [3.83, 12.34] | 32.14 [16.96, 51.27] | -25.05 [-44.62, -9.35] | **< 0.001** |
| **Sessile invertebrate biomass** | g DW m<sup>-2</sup> | 4.42 [0.00, 12.91] | 61.49 [35.07, 93.94] | -57.06 [-89.90, -29.90] | **< 0.001** |
| ***Fucus* carbon stock** | g C m<sup>-2</sup> | 339.58 [250.51, 435.14] | 287.70 [162.47, 471.07] | 51.88 [-147.71, 210.02] | 0.5136 |
| **Filamentous epiphyte carbon stock** | g C m<sup>-2</sup> | 2.42 [1.31, 4.33] | 9.60 [4.85, 16.18] | -7.18 [-14.03, -1.94] | **0.002** |
| **Net photosynthesis** | mg C m<sup>-2</sup> h<sup>-1</sup> | 224.90 [142.99, 321.87] | 181.89 [97.34, 326.76] | 43.01 [-118.86, 174.52] | 0.514 |
| **Respiration** | mg C m<sup>-2</sup> h<sup>-1</sup> | -114.70 [-166.43, -78.36] | -102.66 [-150.39, -70.02] | -12.05 [-73.44, 49.07] | 0.6692 |
| **Net DOC flux** | mg C m<sup>-2</sup> h<sup>-1</sup> | 6.77 [3.08, 11.07] | 16.14 [9.38, 29.12] | -9.37 [-22.88, -0.95] | **0.024** |

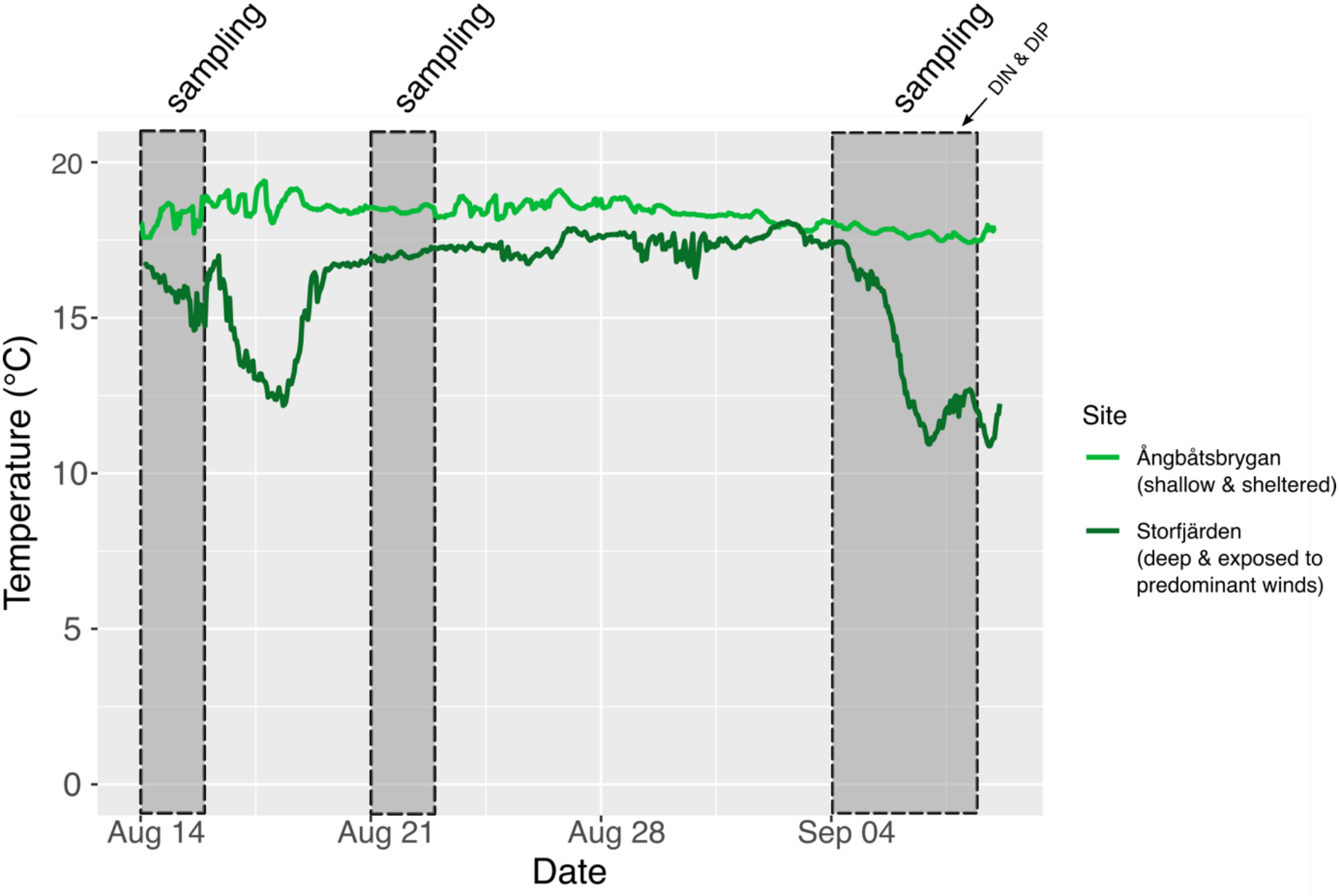
Hourly water temperature (°C) from two monitoring buoys near Tvarminne Zoological Station, during late summer 2023 (https://www.helsinki.fi/en/research-stations/tvarminne-zoologicalstation/research/monicoast). Dashed lines indicate sampling periods of *F. vesiculosus,* whereby one exposed and one sheltered site were sampled during each sampling period (i.e. total of 6 sites). Water samples for dissolved nutrient qualification were sampled on the last day of the experiment (08.09.23).

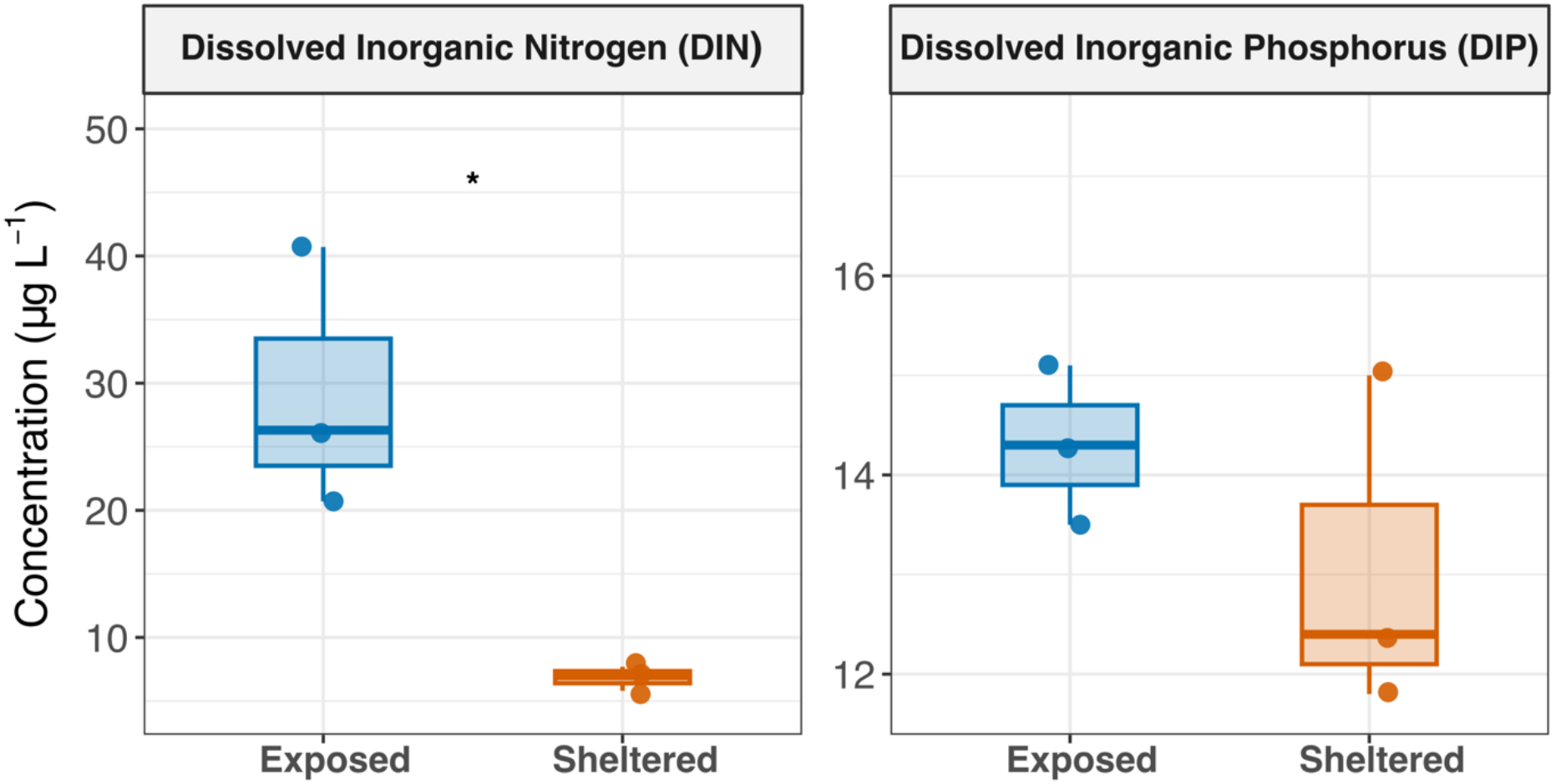
Box and whisker plots of (a) total dissolve inorganic nitrogen (DIN) and (b) total dissolved inorganic phosphorous (DIP) in the water column sampled from 3 wave exposed and 3 moderately sheltered sites in Tvärminne archipelago (n = 3 for each category, with one sample from each site). The centre line indicates the median, the bottom and top hinges of the box and whiskers plot correspond to the 25th and 75th percentiles, and the bottom and top whiskers extend from the hinge to the lowest and highest value, respectively (maximum 1.5× interquartile range from the hinge). Differences between exposure regimes are indicated with asterix (p value < 0.05 *).

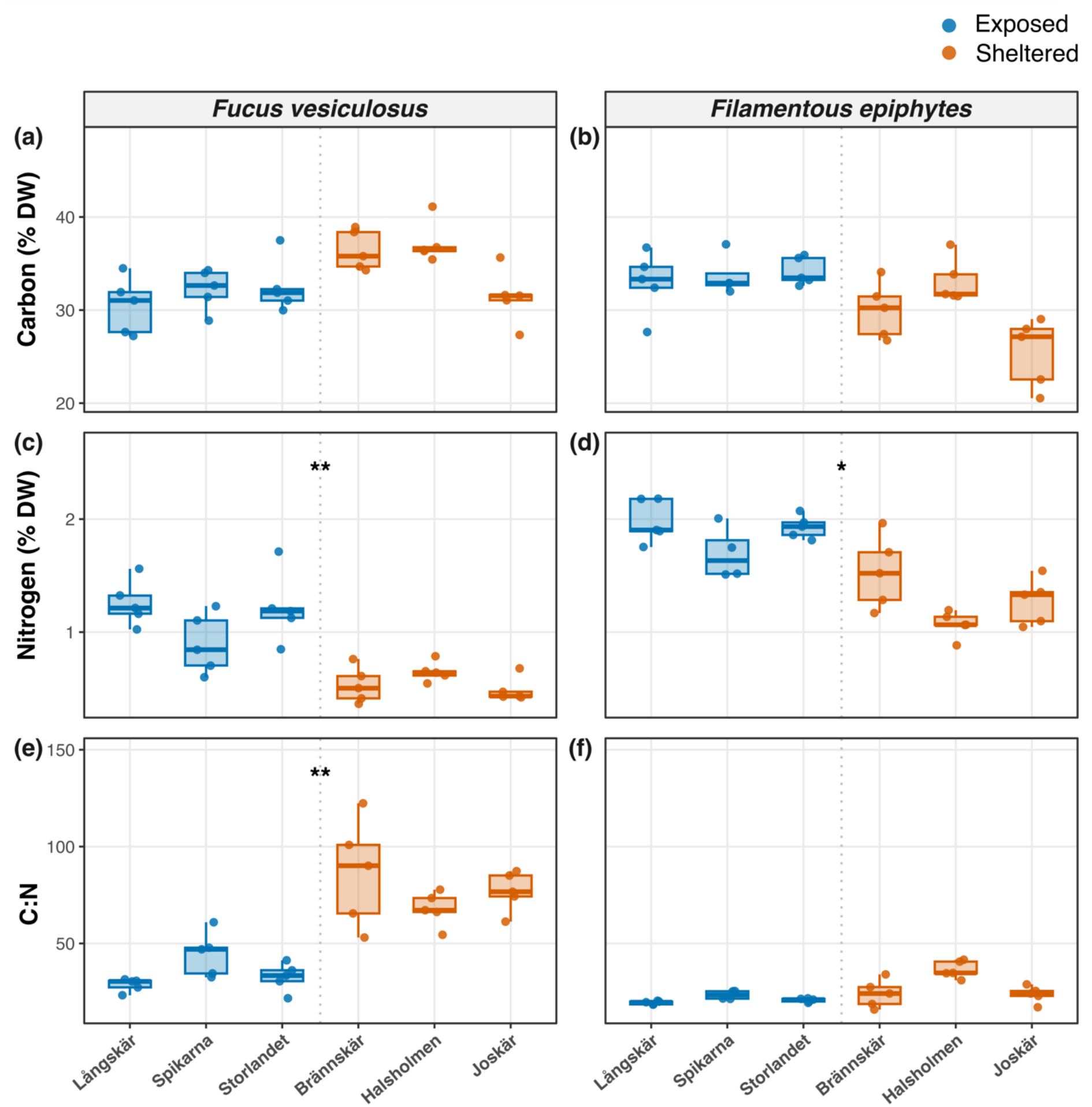
Box and whisker plots of tissue carbon content, nitrogen content, and molar C:N ratio of *F. vesiculosus* (panels a,c & e) and associated filamentous epiphytes (panels b,d &f) sampled from 3 wave exposed and 3 moderately sheltered sites in Tvärminne archipelago (n = 5, apart from filamentous epiphytes from Spikarna where n = 4; panels b,d &f). The centre line indicates the median, the bottom and top hinges of the box and whiskers plot correspond to the 25th and 75th percentiles, and the bottom and top whiskers extend from the hinge to the lowest and highest value, respectively (maximum 1.5× interquartile range from the hinge). Differences between exposure regimes are indicated with asterix (p value < 0.01 **, p value < 0.05 *).

